# Network toxicology identifies candidate diagnostic genes and C5AR1-linked myeloid remodeling in aromatic amine-related NSCLC

**DOI:** 10.64898/2026.12.04.771515

**Authors:** Haoran Cai, Pengyu Chen, Li Tao, Haoran Peng, Qian Geng, Hua Jiang, Lingxiang Liu

## Abstract

Background: Aromatic amines are established carcinogens, but their potential molecular associations with non-small cell lung cancer (NSCLC) remain poorly understood. Methods: Candidate targets of three aromatic amines were integrated with NSCLC transcriptomic signatures using differential expression and co-expression analyses. Machine learning, immune infiltration analysis, single-cell sequencing, and molecular simulations were employed to identify candidate genes and investigate their biological relevance. Results: Among 297 aromatic amine-related targets, 142 overlapped with NSCLC-associated genes. Machine learning prioritized nine candidate genes, with C5AR1 showing substantial predictive contribution and predominant expression in myeloid cells. C5AR1-positive myeloid cells exhibited distinct predicted intercellular communication patterns involving inflammatory and antigen-presentation pathways. Pseudotime analysis suggested declining C5AR1 expression during inferred macrophage state transitions, while molecular simulations indicated potential interactions between selected aromatic amines and C5AR1. Conclusions: This integrative study identifies C5AR1-associated myeloid remodeling as a potential molecular link between aromatic amine-related signatures and the NSCLC immune microenvironment, providing a framework for future exposure-stratified studies and experimental validation.

## Introduction

Lung cancer remains one of the leading causes of cancer-related morbidity and mortality worldwide. According to GLOBOCAN 2022, approximately 20 million new cancer cases were reported globally, of which lung cancer accounted for approximately 2.5 million cases (12.4%), making it the most frequently diagnosed cancer(Bray et al., 2024). In addition to genetic susceptibility and cigarette smoking, environmental and occupational exposures contribute to lung carcinogenesis(Smolarz et al., 2025).. Chemical pollutants, including aromatic amines and polycyclic aromatic hydrocarbons, may influence cancer development through genotoxic damage, oxidative stress, inflammatory responses, and disruption of local immune homeostasis(Steiling and Kathuria, 2024). Investigating molecular alterations associated with these exposures may therefore provide additional insights into the environmental factors and biological processes involved in non-small cell lung cancer (NSCLC).

Among these pollutants, aromatic amines warrant particular attention because of their widespread occurrence in tobacco smoke and occupational environments. Three representative compounds, 4-aminobiphenyl (4-ABP), 2-naphthylamine (2-NA), and o-toluidine (o-TOL), have been detected in tobacco smoke and secondhand smoke(Stabbert et al., 2003, Soleimani et al., 2022). These compounds are also associated with occupational exposure in industries involving dyes, rubber, and chemical manufacturing. All three have been classified as Group 1 human carcinogens by the International Agency for Research on Cancer, although the strongest evidence for their carcinogenicity primarily concerns bladder and other urothelial cancers(Loomis et al., 2018). Direct epidemiological and mechanistic evidence linking these compounds specifically to NSCLC remains limited. Nevertheless, experimental findings concerning aromatic amine-associated DNA damage responses in pulmonary epithelial cells(Hölzl-Armstrong et al., 2020, Wise et al., 2022), together with epidemiological observations of increased lung cancer risk in relevant occupational settings(Tomioka et al., 2016), provide a rationale for investigating their potential molecular associations with lung cancer.

Previous investigations into aromatic amine carcinogenicity have predominantly focused on metabolic activation, DNA adduct formation, oxidative stress, and subsequent genomic instability(Neumann, 1986). However, tumor development involves not only genotoxic alterations in epithelial cells but also complex interactions among malignant cells, stromal components, and infiltrating immune cells. Chemical-induced tissue injury and inflammatory responses may influence immune cell recruitment and contribute to alterations in the tumor microenvironment. In particular, complement-mediated inflammatory signaling, G protein-coupled receptor pathways, and changes in monocyte/macrophage states may represent potential links between environmental exposures and tumor-associated immune remodeling(Corrales et al., 2012). These observations suggest that examining aromatic amine-related molecular signatures in the context of the tumor immune microenvironment may provide additional insights beyond conventional genotoxic mechanisms, although their direct involvement in NSCLC immune remodeling remains to be established.

Despite growing knowledge of aromatic amine carcinogenicity, their potential molecular associations with NSCLC, particularly within the tumor immune microenvironment, remain insufficiently characterized. In this study, we integrated network toxicology and transcriptomic analyses to identify candidate genes shared between three representative aromatic amines and NSCLC, followed by machine-learning-based prioritization. Immune infiltration and single-cell RNA sequencing analyses were used to characterize the cellular distribution and microenvironmental associations of candidate genes, while molecular docking and molecular dynamics simulations explored potential compound–protein interactions. Through this integrative approach, we aimed to identify candidate molecular links between aromatic amine-related signatures and myeloid remodeling in NSCLC, providing a basis for future exposure-stratified investigations and experimental validation. The overall study design is summarized in Fig.1.

**Figure 1.**
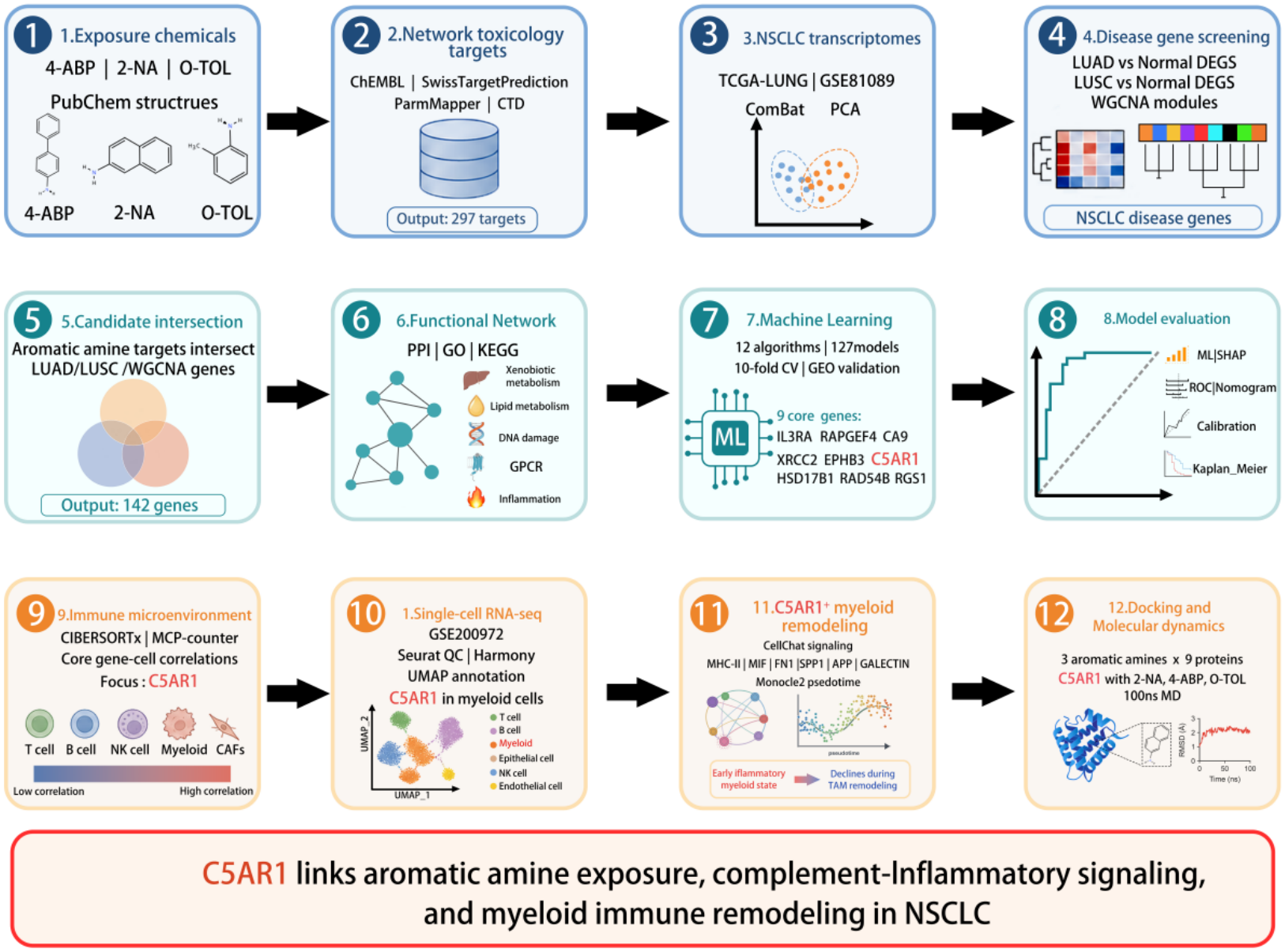
Graphical abstract. Integrated network toxicology, transcriptomic, machine-learning, single-cell, and molecular simulation analyses delineate a C5AR1-centered molecular landscape that may link aromatic amine exposure to complement-inflammatory signaling and myeloid immune remodeling in non-small cell lung cancer (NSCLC).

## Materials and Methods

### Dataset preparation and batch-effect correction

NSCLC-related transcriptomic expression data were obtained from The Cancer Genome Atlas(TCGA)and the Gene Expression Omnibus(GEO; https://www.ncbi.nlm.nih.gov/geo/)databases, including TCGA-LUNG(n = 1129), GSE81089(n = 218), GSE18842(n = 91), GSE19188(n = 156), and GSE30219(n = 307)(Mezheyeuski et al., 2018, Sanchez-Palencia et al., 2011, Hou et al., 2010, Rousseaux et al., 2013). TCGA-LUNG and GSE81089 were included in the training set to construct the NSCLC disease-side expression profile and screen differentially expressed genes. Among them, the TCGA-LUNG dataset contains bulk RNA-seq expression matrices and clinicopathological annotation information for lung adenocarcinoma(LUAD), lung squamous cell carcinoma(LUSC), and normal lung tissue samples. GSE81089 is a high-throughput RNA-sequencing dataset containing NSCLC tumor tissues and normal lung tissue samples, with histological subtype information provided. According to pathological annotations, tumor samples in TCGA-LUNG and GSE81089 were labeled as LUAD or LUSC, while normal tissue samples were labeled as Normal. After excluding samples with unclear histological annotations, 1081 samples from TCGA-LUNG and 194 samples from GSE81089 were finally retained for integrated analysis of the training set. Ultimately, the training set included 130 Normal, 624 LUAD, and 521 LUSC samples.

For TCGA-LUNG, a preprocessed RNA-seq expression matrix was used. For GSE81089, the raw matrix was first normalized using size factors in DESeq2 and then subjected to log2 transformation. To integrate the two training cohorts, TCGA-LUNG and GSE81089, and considering the potential batch effects between data from different sources, the empirical Bayes batch-effect correction method (ComBat) method in the surrogate variable analysis (SVA) package was applied to correct batch effects in the merged training expression matrix (Zhang et al., 2020). Data source was defined as the batch variable, while tissue status or pathological grouping was included in the model as a biological covariate to preserve, as much as possible, the true biological differences between NSCLC and normal lung tissues. Principal component analysis (PCA) was performed before and after batch correction to evaluate the effectiveness of ComBat in correcting non-biological differences between cohorts. In addition, three independent GEO microarray expression datasets, GSE18842, GSE19188, and GSE30219, were included as external validation sets. GSE18842 contains lung cancer tissues and control samples; GSE19188 contains early-stage NSCLC tumors and adjacent normal lung tissue samples; and GSE30219 contains lung tumor and non-tumor lung tissue samples. These validation cohorts were used in subsequent analyses to assess the expression stability and potential diagnostic generalizability of candidate genes in independent NSCLC datasets.

### Differential expression analysis

Based on the batch-corrected training expression matrix, two subtype-specific comparison cohorts were constructed: LUAD vs Normal and LUSC vs Normal. Differential expression analysis was performed using the limma package. Specifically, linear models were used to fit the expression matrix, and empirical Bayes moderation was applied to adjust gene-level statistics. Multiple testing correction was performed using the Benjamini–Hochberg false discovery rate method. The gene screening thresholds were set as false discovery rate (FDR) < 0.05 and |log2FC| > 1, and genes meeting these criteria were defined as significantly differentially expressed genes. To display differential expression patterns, volcano plots and gene expression heatmaps were generated for the LUAD vs Normal and LUSC vs Normal differential analysis results, respectively, using ggplot2.

### Acquisition of chemical structures and screening of aromatic amine-related targets

In this study, chemical structural information and potential target screening were performed for three toxic aromatic amine compounds, including 4-ABP, 2-NA, and o-TOL. The chemical structure information and two-dimensional structure files of the three chemicals were obtained from the PubChem database(Kim et al., 2023). The canonical simplified molecular-input line-entry system (SMILES) of 4-ABP is C1=CC=C(C=C1)C2=CC=C(C=C2)N, that of 2-NA is C1=CC=C2C=C(C=CC2=C1)N, and that of o-TOL is CC1=CC=CC=C1N. Subsequently, potential targets of each chemical were collected or predicted from four databases: ChEMBL, SwissTargetPrediction, PharmMapper, and the Comparative Toxicogenomics Database(CTD). To reduce false positives, all targets were uniformly converted to gene symbol format, and non-human, non-protein-coding, and unmapped entries were removed. For prediction-based databases, candidate targets with higher scores or probabilities were preferentially retained. For CTD, entries with evidence of chemical–gene interactions or mechanistic relevance were prioritized. Finally, targets from different sources were merged by taking the union to generate an exploratory set of aromatic amine-related candidate targets.(Zdrazil et al., 2024, Davis et al., 2025, Daina et al., 2019, Wang et al., 2017), and Venn diagrams were used to show the overlap among targets from different database sources. Considering the complementarity of the evidence sources and prediction principles of different databases, the union of targets obtained from the four databases was used as the candidate toxicology-related target set for each chemical. Finally, candidate target sets were obtained for 4-ABP, 2-NA, and o-TOL, respectively, and were used for subsequent cross-integration with NSCLC-related gene sets to screen aromatic amine exposure-related NSCLC candidate genes.

### Weighted gene co-expression network analysis

To further identify key co-expression modules associated with NSCLC histological types, weighted gene co-expression network analysis(WGCNA)was performed based on the batch-corrected training set expression matrix(Langfelder and Horvath, 2008). Before analysis, genes with a standard deviation greater than 0.5 were retained for network construction, and quality control was performed through missing value detection and sample hierarchical clustering to exclude missing values and potential outlier samples or genes. Meanwhile, an appropriate soft-thresholding power β was selected within the candidate range of 1–20 to construct the weighted adjacency matrix, which was further transformed into a topological overlap matrix(TOM). Gene clustering was performed based on TOM dissimilarity, and co-expression modules were identified using the dynamic tree cut algorithm, with the minimum module size set to 30 genes. Highly similar modules were further merged according to module eigengenes, with the merge cut height set to 0.4. Correlations between modules and the Normal, LUSC, and LUAD phenotypes were evaluated using Pearson correlation analysis. After comprehensive comparison, the module most strongly correlated with the three phenotypes was selected as the key co-expression module for subsequent integrative analysis with differentially expressed genes and aromatic amine-related targets.

### Screening of aromatic amine exposure-related NSCLC candidate genes

To screen aromatic amine exposure-related NSCLC candidate targets, disease-related gene sets for LUAD and LUSC were first constructed separately. The disease-related gene sets were obtained by taking the union of the differentially expressed genes and WGCNA key module genes for each subtype. Meanwhile, the candidate targets of the three aromatic amines were combined to construct an aromatic amine exposure-related gene set. Subsequently, the aromatic amine exposure-related gene set was intersected with the LUAD and LUSC disease-related gene sets, respectively, to obtain LUAD-related and LUSC-related aromatic amine exposure candidate targets. The intersection results were visualized using Venn diagrams. Because the two types of aromatic amine exposure-related candidate targets showed a high degree of overlap, with an overlap proportion of approximately 94.7%, this suggested that aromatic amine exposure-related targets were highly consistent between LUAD and LUSC. Therefore, in subsequent analyses, the two types of candidate targets were merged and collectively referred to as aromatic amine exposure-related NSCLC candidate targets.

### Protein–protein interaction network construction

To further elucidate the potential functional relationships among aromatic amine exposure-related NSCLC candidate targets, the candidate targets were imported into the STRING database to construct a protein–protein interaction(PPI)network. The species was restricted to Homo sapiens, and the minimum interaction confidence threshold was set to 0.7. Subsequently, the PPI network results obtained from STRING were imported into Cytoscape for network visualization(Szklarczyk et al., 2023, Shannon et al., 2003).

### Functional enrichment analysis

To explore the potential biological functions and pathway mechanisms of aromatic amine exposure-related NSCLC candidate targets, Gene Ontology(GO)and Kyoto Encyclopedia of Genes and Genomes(KEGG)enrichment analyses were performed using the clusterProfiler package(Wu et al., 2021). GO analysis included three categories: biological process(BP), cellular component(CC), and molecular function(MF). Gene annotation was performed based on the org.Hs.eg.db database. GO enrichment results were considered significant at P value < 0.05 and q value < 0.05, and redundant terms were reduced using the simplify function. KEGG pathway enrichment analysis was performed based on the KEGG legacy gene sets from the MSigDB database. Enrichment results were visualized using bubble plots to help reveal the major functional modules and potential molecular mechanisms involved in these targets.

### Machine learning model construction and core gene screening

To screen aromatic amine exposure-related core genes in NSCLC, machine learning-based diagnostic models were constructed using the aforementioned aromatic amine exposure-related NSCLC candidate genes. The sample grouping status was used as the binary outcome variable, with NSCLC samples defined as the positive class and normal samples defined as the negative class. To improve the reliability of model evaluation and reduce the risks of overfitting and information leakage, all procedures for feature selection, model training, and parameter tuning were strictly confined to the cross-validation workflow within the training set. The external validation cohorts were not involved in any step of model construction.

The training set was generated by integrating TCGA-LUNG and GSE81089. During model development, stratified 10-fold cross-validation was performed to evaluate the internal performance of the training set, ensuring that the proportions of NSCLC and normal samples remained relatively stable in each fold. Subsequently, three independent cohorts, GSE18842, GSE19188, and GSE30219, were used for external validation to assess the generalizability of the models across different study cohorts and detection platforms, including RNA-seq and microarray expression datasets. Model performance was primarily evaluated using the area under the receiver operating characteristic curve (AUC) with 95% confidence intervals. Sensitivity, specificity, accuracy, and calibration performance were also reported. Comparisons of AUCs between different models were performed using the DeLong test. Model ranking was based primarily on the mean AUC across the external validation cohorts, whereas the training-set AUC was used only as a reference for internal fitting performance, thereby avoiding optimistic bias caused by selecting models solely according to training-set performance.

In this study, 12 types of machine learning algorithms were integrated, including least absolute shrinkage and selection operator (Lasso), Ridge regression, Elastic Net (ENet), stepwise generalized linear model (Stepglm), partial least squares generalized linear model (plsRglm), generalized linear model boosting (glmBoost), linear discriminant analysis (LDA), Naive Bayes, random forest (RF), gradient boosting machine (GBM), extreme gradient boosting (XGBoost), and support vector machine (SVM). A total of 127 candidate models were constructed according to a predefined list of algorithm combinations. For sequential models, the first algorithm was used for feature selection, and the second algorithm was used for classification model construction. For single-algorithm models, the same algorithm was used for both feature selection and classification modeling. To avoid overly simplified models or unstable feature combinations, models retaining fewer than two features were excluded.

After model evaluation, the AUCs of each candidate model were calculated in the training-set cross-validation procedure and in the three external validation cohorts. The models were then ranked according to the mean AUC across the external validation cohorts, and an AUC heatmap was generated to compare the diagnostic performance of different algorithm combinations. To further identify robust core genes, models showing stable performance in the external validation cohorts and a mean AUC > 0.9 were defined as high-performance models. Subsequently, the occurrence frequency of each feature gene in the high-performance models was calculated. By integrating the average AUCs of the corresponding models and the average expression levels of these genes in the training set, genes that were repeatedly selected by high-performance models, supported by stable expression, and showed favorable diagnostic contribution were identified as aromatic amine exposure-related NSCLC core genes.

### Survival analysis

To evaluate the prognostic significance of aromatic amine exposure-related NSCLC core genes, the gene expression matrix and clinical survival information of tumor samples from the training cohort were integrated. A Cox proportional hazards model was constructed based on the expression levels of core genes, and the risk score of each patient was calculated according to the regression coefficients of the model. During analysis, patients were divided into high-risk and low-risk groups using the median risk score as the cutoff value. Overall survival curves were plotted using the Kaplan–Meier method, and survival differences between the two groups were compared using the log-rank test.

### Model interpretation

To improve the interpretability of the machine learning model, an explanatory analysis framework was constructed based on the final nine core genes. SHapley Additive exPlanations (SHAP) was used to calculate SHAP values for each feature, thereby quantifying the contribution of each core gene to model prediction results. SHAP importance bar plots, beeswarm plots, feature dependence plots, and representative sample force plots were used to display the direction and relative importance of the effects of different genes on model prediction. Furthermore, a multivariate Cox proportional hazards model was constructed by incorporating available clinical variables, including age, sex, clinical stage, histological subtype, and smoking status, to assess whether the nine-gene risk score had independent prognostic significance. The proportional hazards assumption was evaluated using Schoenfeld residuals.

Meanwhile, a multivariable logistic regression model was constructed based on the expression levels of the nine core genes, and a nomogram was plotted to visualize individualized disease risk prediction. Model calibration was internally validated using bootstrap resampling with 1000 resampling iterations, and calibration curves were used to evaluate the consistency between predicted probabilities and actual outcomes. Decision curve analysis(DCA)was also used to assess the potential clinical net benefit of the model under different threshold probabilities. In addition, receiver operating characteristic (ROC) curves were used to evaluate the discriminative ability of the combined diagnostic model.

### Immune infiltration analysis

To evaluate the relationship between core genes and the tumor immune microenvironment, immune infiltration analysis was performed based on the transcriptomic expression matrix of the training set. Cell-type Identification By Estimating Relative Subsets Of RNA Transcripts x (CIBERSORTx) and Microenvironment Cell Populations-counter (MCP-counter) were used to estimate the relative proportions or infiltration scores of immune cell subsets in each sample. For CIBERSORTx analysis, the leukocyte matrix 22 (LM22) signature matrix was applied, and the reliability of deconvolution was assessed using a permutation test; in the main analysis, samples meeting the quality control criterion for the deconvolution P value were retained. Differences in immune cell infiltration between groups were assessed using the Wilcoxon rank-sum test, and multiple testing correction was performed using the Benjamini–Hochberg method. Correlations between the nine core genes and immune cell infiltration scores were evaluated using Spearman correlation analysis, with correlation coefficients and FDR-adjusted P values reported (Becht et al., 2016, Newman et al., 2015). The immune infiltration landscape was visualized using heatmaps and boxplots. Correlations between the core genes and immune cell subsets were further displayed as a heatmap to facilitate interpretation of the potential associations between aromatic amine exposure-related NSCLC core genes and the NSCLC immune microenvironment.

### Single-cell RNA sequencing analysis

The publicly available single-cell RNA sequencing dataset GSE200972 was included in this study to analyze the cellular localization and potential mechanisms of the core genes in the NSCLC tumor microenvironment(Wang et al., 2023). Raw 10X Genomics expression matrices were preprocessed and quality-controlled using the Seurat package. Cells meeting the following criteria were retained: nFeature_RNA > 300, nCount_RNA > 1000, mitochondrial gene proportion < 10%, and hemoglobin-related gene proportion < 1%. Potential doublets were removed using DoubletFinder (Hao et al., 2021). Harmony was then used for batch correction, and unsupervised clustering and uniform manifold approximation and projection (UMAP) visualization were performed based on the corrected low-dimensional space. Cell types were manually annotated according to classical marker genes, and DotPlot was used to validate the major cell populations and the expression distribution of core genes.

CellChat was used to analyze intercellular ligand–receptor communication networks in Tumor and Normal samples, and differences in communication number, communication strength, and related signaling pathways between different tissue states were compared(Jin et al., 2021). Furthermore, tumor myeloid cells were divided into C5AR1-positive and C5AR1-negative subpopulations according to C5AR1 expression status to evaluate the communication characteristics of C5AR1-related myeloid cells. To explore the dynamic changes of C5AR1 during state transitions of tumor myeloid cells, myeloid subpopulations were reclustered and subjected to pseudotime analysis using Monocle2, and branch-dependent expression genes were identified using branched expression analysis modeling (BEAM) (Qiu et al., 2017). Subsequently, the dynamic expression module containing C5AR1 was extracted for enrichment analysis to elucidate the functional processes and signaling pathways potentially involved in C5AR1-related myeloid cell states.

### Molecular docking

To evaluate the potential binding ability between the three aromatic amine compounds and core target proteins, molecular docking analysis was performed for 4-ABP, 2-NA, and o-TOL with the nine core target proteins. The structure-data file (SDF) structure files of the ligands were obtained from the PubChem database, and the three-dimensional structures of the proteins were obtained from the UniProt database. For receptor proteins, water molecules and original small-molecule ligands were removed using PyMOL, followed by hydrogen addition, charge calculation, and Protein Data Bank, Partial Charge (Q), and Atom Type (T) file format (PDBQT) format conversion using AutoDockTools. Ligands were converted into Tripos Mol2 molecular structure file format (MOL2) format using PyMOL and then processed in the same manner. Molecular docking was performed using AutoDock Vina. Docking boxes were set according to receptor structures, and the binding energy of each ligand–receptor complex was recorded after docking. The docking results of the nine core target proteins with the three aromatic amines were used for binding energy comparison, and the docking conformations of C5AR1 with the three aromatic amines were further visualized using PyMOL.

### Molecular dynamics simulation

To further evaluate the dynamic stability of key ligand–protein complexes, molecular dynamics simulations of C5AR1 with the three aromatic amines were performed using GROMACS. The simulation systems were parameterized using the Chemistry at HARvard Macromolecular Mechanics (CHARMM36-jul2022) force field(Huang et al., 2017) and solvated in a transferable intermolecular potential with 3 points (TIP3P) explicit water model box. The systems were simulated under constant temperature and pressure conditions, with the simulation ensemble set to constant number of particles, pressure, and temperature ensemble (NPT). The production molecular dynamics simulation lasted 100 ns. The simulation trajectories were used to evaluate the conformational stability of the ligand–protein complexes and the maintenance of interactions in a dynamic environment.

### Clinical trial registration

Clinical trail number: not applicable.

## Results

### Identification of candidate target proteins for 4-ABP, 2-NA, and o-TOL

Chemical structural information and two-dimensional structure files for the three chemicals were obtained from the PubChem database(Fig.2A). ChEMBL, SwissTargetPrediction, PharmMapper, and CTD databases were then used to systematically identify potential and reported target proteins of the three compounds in humans. A total of 297 putative targets were identified, including 172 targets for 4-ABP, 173 targets for 2-NA, and 55 targets for o-TOL(Fig.2B, FigS1C-D). However, target prediction based solely on chemical information is insufficient to demonstrate a direct biological association with lung cancer. Therefore, further cross-restriction with disease-related expression profiles was required.

**Figure 2.**
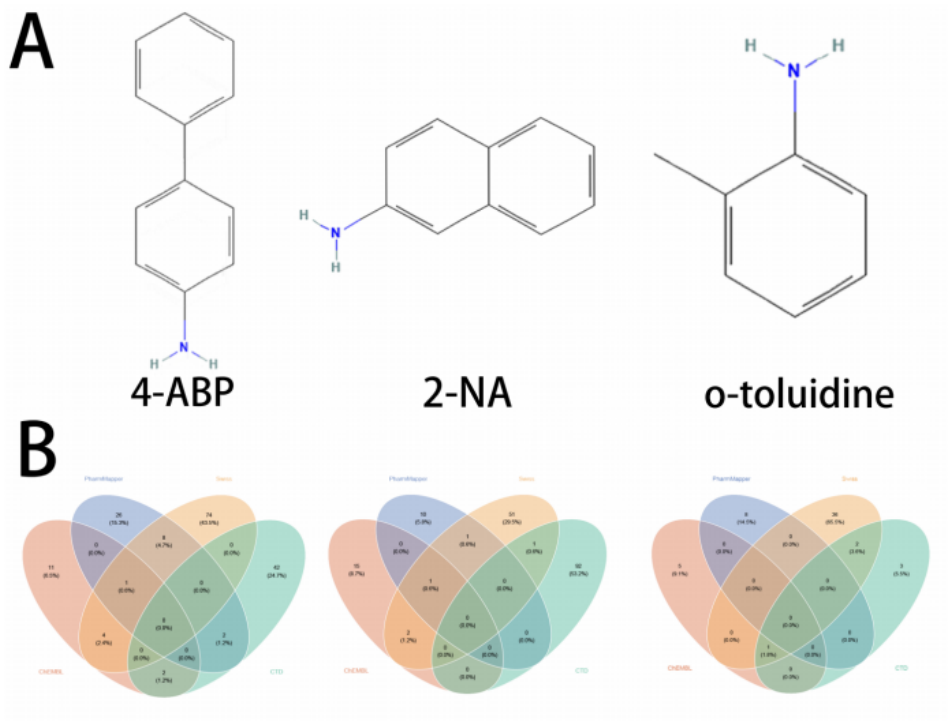
Identification of candidate targets of three aromatic amines. (A) Chemical structures of 4-aminobiphenyl (4-ABP), 2-naphthylamine (2-NA), and o-toluidine (o-TOL) retrieved from PubChem. (B) Potential human targets of the three compounds were collected or predicted using ChEMBL, SwissTargetPrediction, PharmMapper, and the Comparative Toxicogenomics Database (CTD), yielding 297 nonredundant aromatic amine-related targets.

### Identification of differentially expressed genes and co-expression modules in lung cancer

To construct disease-side molecular features of NSCLC, this study integrated the TCGA-LUNG cohort and the GEO dataset GSE81089, followed by batch-effect correction for data from different sources. PCA results showed that, after correction, samples from different cohorts were distributed more evenly, suggesting that non-biological batch differences were substantially attenuated(Fig.3A-B). Based on the corrected expression matrix, transcriptomic differences between LUAD/LUSC and Normal samples were analyzed separately. A total of 4,071 differentially expressed genes(DEGs)were identified in LUAD, and 4,309 DEGs were identified in LUSC. Volcano plots and heatmaps further indicated that both major histological subtypes of NSCLC exhibited marked tumor-associated transcriptomic remodeling(Fig.3C–F).

**Figure 3.**
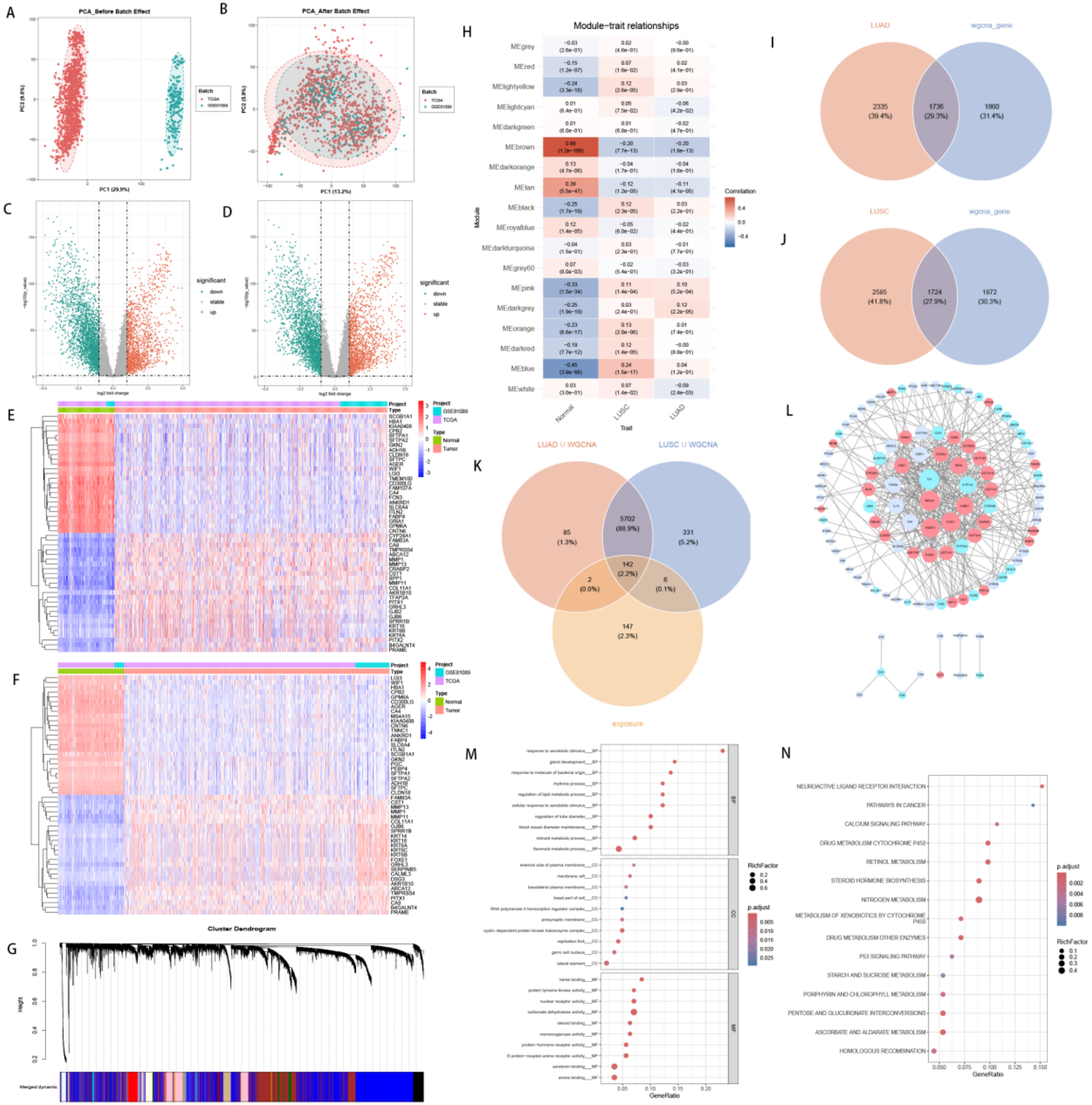
Integration of aromatic amine-related targets with NSCLC transcriptomic signatures. (A-B) Principal component analysis before and after ComBat batch-effect correction of the integrated TCGA-LUNG and GSE81089 training cohorts. (C-F) Volcano plots and heatmaps of differentially expressed genes in lung adenocarcinoma (LUAD) versus normal lung tissue and lung squamous cell carcinoma (LUSC) versus normal lung tissue. (G) Workflow and module detection of weighted gene co-expression network analysis (WGCNA). (H) Correlations between co-expression modules and clinical phenotypes. (I-J) Identification of the brown module associated with normal lung tissue. (K) Overlap of aromatic amine-related targets with LUAD- and LUSC-associated genes. (L) Protein-protein interaction network of the 142 candidate genes potentially associated with aromatic amine exposure in NSCLC. (M-N) Gene Ontology and Kyoto Encyclopedia of Genes and Genomes enrichment analyses of the 142 candidate genes.

On this basis, WGCNA was further applied to identify co-expression gene modules associated with NSCLC histological phenotypes (Fig.3G, FigS2A). Based on the batch-corrected training expression matrix, 18 co-expression modules were identified. Module–trait correlation analysis showed that the brown module was most significantly and positively correlated with the Normal phenotype, while negatively correlated with the LUAD and LUSC phenotypes, suggesting that this module may be enriched for potential tumor-suppressive factors or may reflect normal tissue functional programs attenuated during NSCLC development (Fig.3H). Therefore, this module was subsequently defined as a module associated with the loss of normal lung homeostasis and was integrated with differentially expressed genes and aromatic amine candidate targets for further screening (Fig.3I–J).

### Screening of potential disease targets possibly associated with 4-ABP, 2-NA, and o-TOL in lung cancer

In this study, DEGs from LUAD and LUSC were integrated with genes from the key WGCNA module, and the resulting disease-related gene sets were further intersected with the candidate targets of 4-ABP, 2-NA, and o-TOL. The results showed that LUAD and LUSC displayed a high degree of consistency at the level of aromatic amine-related candidate targets. This finding suggests that these three aromatic amine compounds may be more closely related to shared molecular pathological processes in NSCLC rather than to a specific histological subtype(Fig.3K). Therefore, LUAD and LUSC were not analyzed separately in subsequent analyses. Instead, the two candidate target sets were merged and uniformly defined as the aromatic amine exposure-related NSCLC candidate gene set. Finally, 142 potential aromatic amine exposure-related NSCLC candidate genes were obtained. The PPI network showed extensive protein–protein interactions among these genes, indicating their potential biological relevance (Fig.3L).

Subsequently, GO and KEGG enrichment analyses were performed for the 142 candidate genes. The results showed that these genes were mainly enriched in biological processes such as xenobiotic metabolism, lipid metabolism, retinoic acid metabolism, DNA damage response, and receptor-mediated signal transduction. Notably, multiple fibronectin 1(GPCR)-related signaling pathways were involved in the enrichment results, including inflammatory chemokine receptors, amine neurotransmitter receptors, hormone-regulated receptors, and vascular regulation-related receptors(Fig.3M–N). These findings suggest that environmental exposure may be linked to cellular metabolism, inflammatory responses, and tumor microenvironment remodeling through multilayered GPCR signaling networks. Such processes may act together with metabolic reprogramming, genotoxic damage, and signaling pathway activation to participate in the development and progression of NSCLC.

### Machine learning-based screening of aromatic amine exposure-related NSCLC core genes

Using the integrated TCGA and GSE81089 dataset as the training set, 127 machine learning models were constructed based on the 142 candidate genes, and model performance was evaluated using 10-fold cross-validation. To further assess model generalizability, three independent datasets(GSE18842, GSE19188, and GSE30219)were used for external validation, and the mean AUC across the training set and the three external validation cohorts was used as a comprehensive evaluation metric(Fig.4A). The results indicated that multiple machine learning models showed relatively good consistency and robustness(Fig.S2B-C). For stability considerations, all models with an average AUC greater than 0.9 were selected(93 machine learning models in total). Feature gene information from these models was integrated, and genes were ranked according to their occurrence frequency. The top 15 high-frequency feature genes were selected, and low-expression genes within the bottom 20% of the overall expression distribution were removed. By integrating feature occurrence frequency in high-performing models, the corresponding mean AUC values, and gene expression levels, nine core candidate genes were ultimately identified: IL3RA, RAPGEF4, CA9, XRCC2, EPHB3, C5AR1, HSD17B1, RAD54B, and RGS1. These genes constitute candidate diagnostic features potentially associated with aromatic amine exposure-related NSCLC; however, they remain candidate molecules identified through bioinformatics and machine learning analyses and should not yet be regarded as validated clinical diagnostic biomarkers.

**Figure 4.**
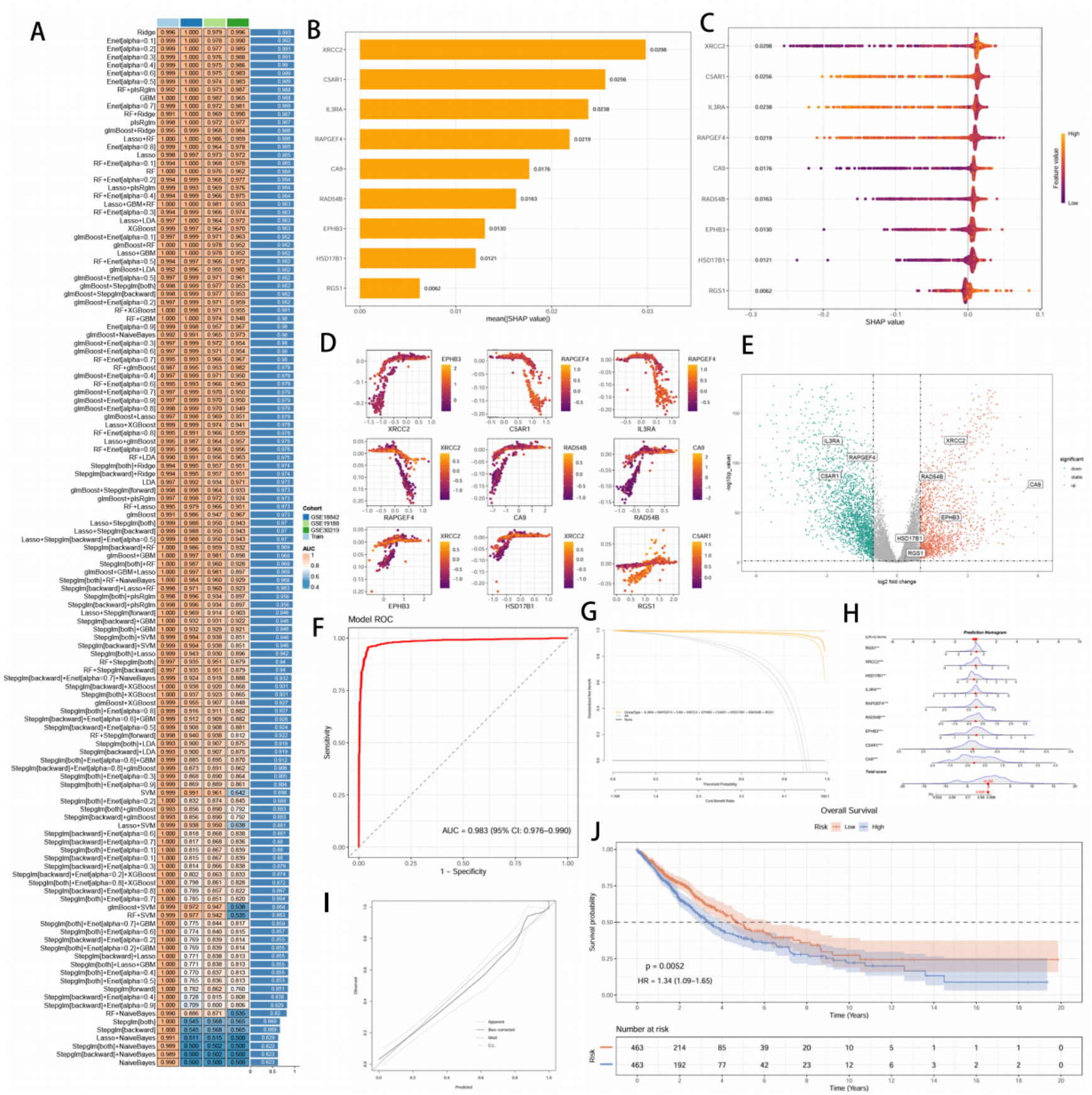
Machine-learning identification and evaluation of nine core candidate genes for aromatic amine-related NSCLC. (A) Performance of 127 machine-learning models assessed by 10-fold cross-validation in the training cohort and external validation in GSE18842, GSE19188, and GSE30219. (B-D) SHAPley Additive exPlanations (SHAP) analyses of the optimal random forest model, showing feature importance, the distribution and direction of feature effects, and representative feature-response relationships. (E) Volcano plot of differentially expressed genes between NSCLC and normal tissues, with the nine machine learning-derived core genes highlighted. (F) Receiver operating characteristic curve for the nine-gene logistic regression model. (G) Decision-curve analysis. (H) Nomogram based on the nine-gene model. (I) Calibration curve after bootstrap internal validation. (J) Kaplan-Meier overall-survival analysis according to the nine-gene risk score.

To clarify the contribution of these genes to model prediction, single-algorithm classification models were reconstructed based on the nine genes, and the best-performing RF model was selected for SHAP analysis. The SHAP results showed that XRCC2 and C5AR1 made relatively high contributions to the model. Overall, increased expression of XRCC2, CA9, RAD54B, HSD17B1, EPHB3, and RGS1 tended to drive the model prediction toward the Tumor class, whereas increased expression of C5AR1, IL3RA, and RAPGEF4 tended to drive the prediction toward the Normal class (Fig.4B–D). The effects of these genes did not appear to follow a simple linear pattern, but instead showed certain threshold-like effects, reflecting the complexity of molecular regulation during tumor development. In addition, volcano plots further displayed the differential expression patterns of the core genes between NSCLC and normal tissues(Fig.4E). Notably, the differential expression results generally supported the prediction directions suggested by SHAP analysis; that is, genes upregulated in tumors mostly contributed positively to tumor prediction, and vice versa.

### Model validation and visual evaluation of aromatic amine exposure-related core gene signatures

To evaluate the diagnostic stability and potential application value of the nine exposure-related core genes, this study constructed a multivariable logistic regression model using sample grouping status, namely NSCLC versus Normal, as the binary outcome variable and the expression levels of the core genes as independent variables. Prediction scores were obtained for each sample, followed by ROC curve analysis, decision curve analysis(DCA), nomogram construction, and calibration curve analysis to systematically assess model discrimination, potential clinical net benefit, and predictive consistency.

The ROC analysis of the nine-gene combined logistic model showed that it could distinguish NSCLC samples from normal samples with an AUC of 0.983 (95% CI: 0.976–0.990), indicating strong discriminative performance (Fig.4F).The decision curve indicated that the model provided a higher net benefit than the “treat-all” and “treat-none” reference strategies, suggesting potential practical value under certain threshold probabilities(Fig.4G, Fig.S2D). Subsequently, a nomogram based on the nine-gene combined model was constructed to visualize the relative contribution of different gene expression levels to the model prediction score(Fig.4H). Internal calibration using bootstrap resampling showed that the predicted probabilities were generally consistent with the observed probabilities, suggesting acceptable internal calibration performance(Fig.4I). In addition, to evaluate the prognostic relevance of the core genes, a prognostic risk score was further constructed based on the nine-gene expression signature in tumor samples, and patients were divided into high- and low-risk groups according to the median risk score. Kaplan–Meier survival analysis showed that patients in the high-risk group had significantly lower overall survival than those in the low-risk group, suggesting that the core genes may not only have diagnostic discriminative value for NSCLC but may also be associated with patient prognosis(Fig.4J).

### Aromatic amine exposure-related core gene signatures and the immune infiltration landscape

To further explore the relationship between aromatic amine exposure-related core genes and the NSCLC tumor immune microenvironment, two immune infiltration estimation methods, CIBERSORTx and MCP-counter, were used to analyze differences in immune and stromal components between NSCLC and normal tissues(Fig.5A–C, Fig.S5G). MCP-counter suggested that CAF-related scores were significantly increased in NSCLC, indicating enhanced tumor stromal responses and fibroblast activation. This was accompanied by significantly decreased overall myeloid cell and cytotoxicity scores, whereas B-cell scores were generally increased. CIBERSORTx showed that M1 macrophages were significantly increased in NSCLC, accompanied by an increasing trend in M2 macrophages, whereas monocytes were significantly reduced. B-cell-related subpopulations were generally increased, particularly naïve B cells and plasma cells, along with a significant increase in Tfh cells. In contrast, most effector immune cell components, including CD8 T cells, natural killer (NK cells), and CD4 T cells, were significantly reduced. Overall, CIBERSORTx and MCP-counter consistently indicated immune microenvironment remodeling in NSCLC tissues, characterized by increased stromal components, altered myeloid composition, reduced effector immune cells, and enhanced B-cell/Tfh-related signals. Because the two methods use different metrics, CIBERSORTx reflects relative cell proportions, whereas MCP-counter reflects cell infiltration scores.

**Figure 5.**
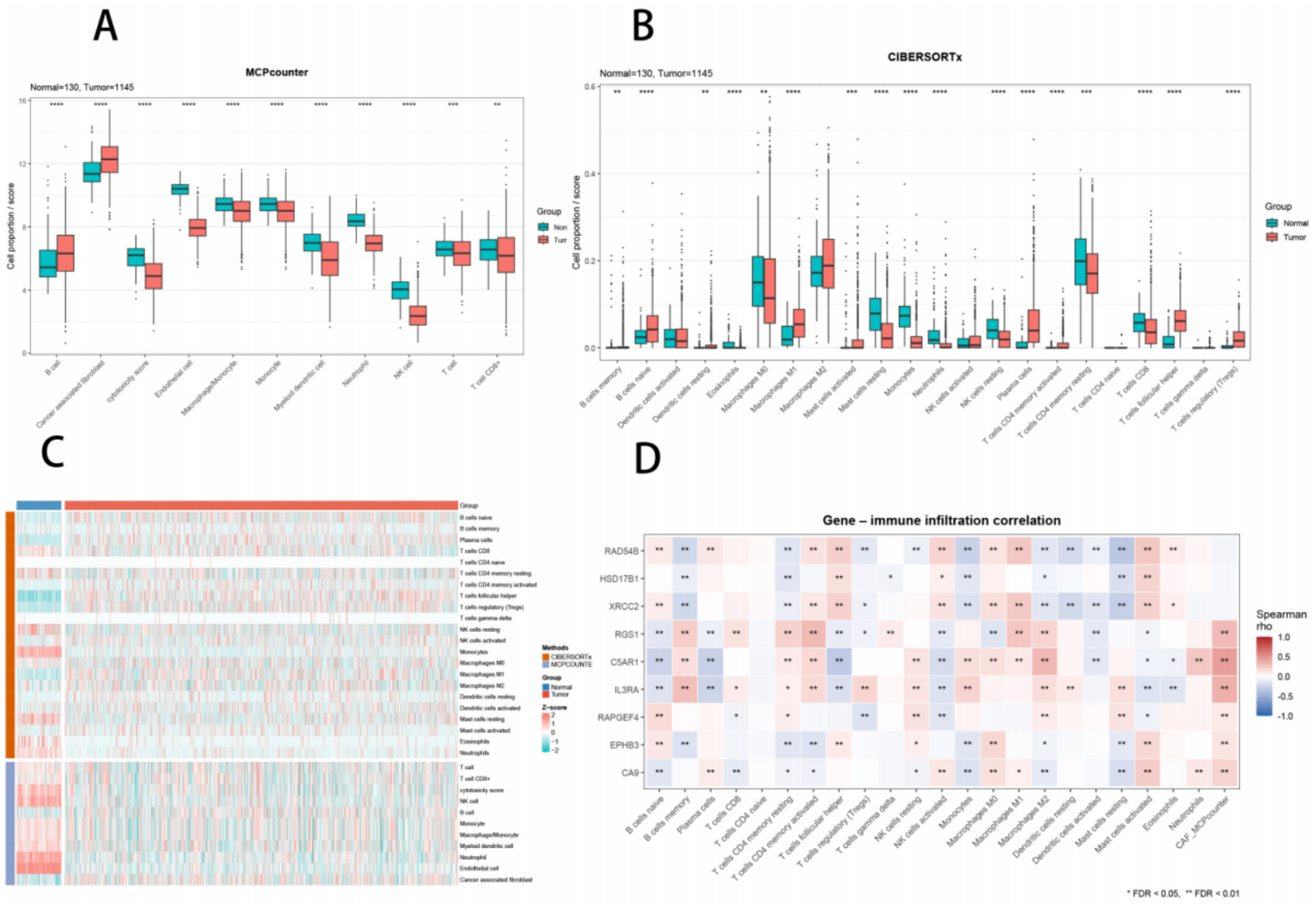
Immune microenvironment characteristics of NSCLC and their associations with core candidate genes. (A-C) Comparison of immune and stromal cell components between NSCLC and normal lung tissue, estimated using CIBERSORTx and MCP-counter. (D) Spearman correlation heatmap showing associations between expression of the nine core genes and immune-cell infiltration estimates. CIBERSORTx results represent relative cell proportions, whereas MCP-counter results represent abundance scores.

To further clarify the potential associations between the nine core genes and immune infiltration components, Spearman correlation analysis was used to evaluate the relationships between each gene and different immune cell scores(Fig.5D). The results showed that RAD54B and XRCC2 exhibited similar immune-related patterns. Both genes were positively correlated with components such as M1 macrophages, activated NK cells, activated mast cells, and Tfh cells, suggesting that they may be associated with DNA damage response, inflammatory activation, and enhanced tumor immune responses. RGS1 also showed certain positive correlations with CD4+ T cells, CD8+ T cells, natural killer T (NKT) cells, cancer-associated fibroblasts (CAFs), and M1/M2 macrophages.

By contrast, C5AR1 and IL3RA showed relatively distinct immune association patterns. Both genes were positively correlated with monocytes, M2 macrophages, and some stromal-related components, but negatively correlated with immune effector or humoral immune components such as activated NK cells, Tfh cells, and plasma cells. Combined with the differential expression and SHAP analysis results, C5AR1 was generally expressed at lower levels in non-small cell lung cancer (NSCLC) tissues, and higher C5AR1 expression tended to support classification as Normal. This suggests that C5AR1 may reflect myeloid immune homeostasis, complement sensing, and inflammatory surveillance features related to monocyte–macrophage populations in normal lung tissue. In addition, the positive correlations of C5AR1 with monocytes, M2 macrophages, and CAFs suggest that C5AR1-related myeloid states may still be associated with immunosuppressive microenvironment remodeling in tumors, such as reduced effector immune cell infiltration. Notably, the relatively decreased C5AR1 expression observed in tumor tissues in the integrated TCGA-LUNG and GSE81089 cohort, independent validation cohorts, and single-cell data was not fully consistent with some previous studies reporting increased C5AR1 expression in NSCLC(Gu et al., 2013). This indicates that changes in C5AR1 expression should not be interpreted simply as a unidirectional pro-tumor or anti-tumor effect, but may instead depend strongly on functional remodeling, cellular composition, and tissue state.

Based on the above results, we considered C5AR1 to have relatively high mechanistic interpretability among the nine core genes. It showed the highest single-gene AUC(0.978), a relatively clear direction of contribution in the model, and well-defined characteristics as a membrane receptor with myeloid cell localization. Considering its model contribution, single-gene discriminative ability, membrane receptor feature, involvement in complement-related inflammation, and myeloid cell localization, C5AR1 was selected for subsequent mechanistic analyses. Notably, changes in bulk C5AR1 expression may reflect combined effects of cell composition, tissue state, and myeloid functional remodeling; therefore, its biological role should not be simply interpreted as unidirectionally pro- or anti-tumorigenic.

### Cell–cell communication characteristics of myeloid cells with differential C5AR1 expression

To further explore the potential role of C5AR1 in shaping the immune microenvironment of NSCLC, the GSE200972 dataset was selected for single-cell RNA sequencing(scRNA-seq)analysis. Considering the predominant expression of C5AR1 in myeloid cells, after quality control, data normalization, doublet removal, batch correction, and cell type annotation(Fig.6A–C, Fig.S3E-F). We then performed detailed cell-type annotation of the single-cell data using canonical marker genes, and compared the cell-type proportions between normal and tumor tissues(Fig.S4A-D). In NSCLC tumors, cytotoxic immune cells were reduced, while immunoregulatory populations such as Tregs, mast cells, and DC-related cells were increased. These changes suggest that the NSCLC tumor microenvironment is remodeled toward an immunosuppressive state. The myeloid cell population was divided into two groups: Myeloid_C5AR1+ and Myeloid_C5AR1−. CellChat was then used to infer differences in cell–cell communication between these two myeloid subsets and epithelial cells, fibroblasts, lymphocytes, lymphatic endothelial cells, and vascular endothelial cells(Fig.S6A-F).

**Figure 6.**
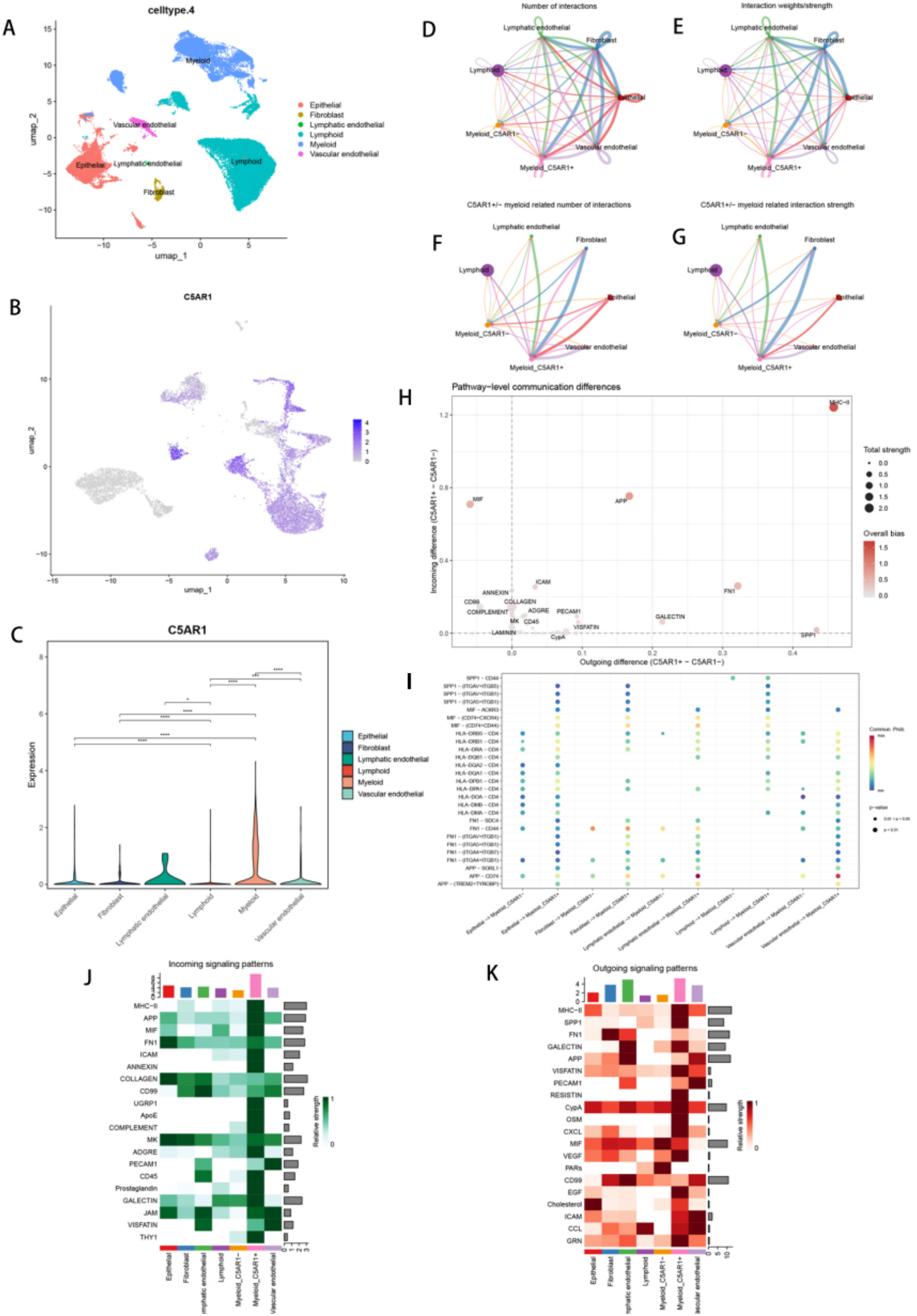
Single-cell characterization of C5AR1-positive myeloid cells and their intercellular communication in NSCLC. (A-C) Quality control, batch correction, dimensionality reduction, and cell-type annotation of the GSE200972 single-cell RNA-sequencing dataset. (D-G) Comparison of the number and strength of cell-cell communications between Myeloid_C5AR1+ and Myeloid_C5AR1− cells. (H) Signaling pathways differentially enriched between Myeloid_C5AR1+ and Myeloid_C5AR1− cells. (I) Comparison of ligand-receptor interactions received by Myeloid_C5AR1+ and Myeloid_C5AR1− cells. (J-K) Incoming and outgoing communication profiles of Myeloid_C5AR1+ cells. MHC-II, MIF, APP, FN1, GALECTIN, and SPP1 signaling pathways were prominent in the C5AR1-positive myeloid communication network.

The communication analysis suggested that, compared with Myeloid_C5AR1−cells, Myeloid_C5AR1+ cells exhibited higher inferred communication strength and a greater number of interactions(Fig.6D-G), indicating that Myeloid_C5AR1+ cells may have more active intercellular interaction features within the NSCLC microenvironment. At the pathway level, signaling pathways such as MHC-II, MIF, APP, FN1, GALECTIN, and SPP1 appeared to be more prominent in communications involving Myeloid_C5AR1+ cells(Fig.6H). In addition, given the membrane receptor properties of C5AR1, ligand–receptor pair-level analysis was performed by considering myeloid cells as signal-receiving cells. The results showed that Myeloid_C5AR1+ cells were involved in multiple enhanced communication axes with various cell types, including HLA-II–CD4, MIF–CD74/CXCR4, SPP1– CD44/integrin, and FN1–CD44/integrin axes(Fig.6I). These signaling axes are related to antigen presentation, inflammatory regulation, cell migration and adhesion, and extracellular matrix remodeling, respectively. These findings suggest that Myeloid_C5AR1+ cells may not represent a simple inflammatory cell population, but rather a myeloid subset potentially involved in immune regulation, antigen presentation, and tissue remodeling.

Subsequently, incoming and outgoing signaling pathways of the two myeloid subsets were analyzed and visualized using heatmaps(Fig.6J-K, Fig.S6G-H). Comparative analysis suggested that Myeloid_C5AR1+ cells could receive relatively strong signals from epithelial cells, fibroblasts, and endothelial cells, while also transmitting signals to other cell types through pathways such as MIF, MHC-II, SPP1, FN1, VEGF, and CXCL9(Fig.S6I). These results suggest that Myeloid_C5AR1+ cells may occupy an important position in the interaction network among tumor epithelial cells, CAFs, endothelial cells, and immune cells, and may participate in inflammatory maintenance, immune regulation, and stromal remodeling in the NSCLC microenvironment.

### Pseudotime trajectory and functional module analysis of C5AR1-related myeloid cells

To better characterize the dynamic expression pattern and potential functional positioning of C5AR1 across different myeloid subpopulations, myeloid cells in the single-cell dataset were reclustered(Fig.7A). Considering that mast cells, lymphocytes, and other non-monocyte/macrophage lineage cells are not suitable for inclusion in the same continuous state-transition trajectory, only key subpopulations were retained for pseudotime analysis, including Mon FCN1+, Mon Neutrophil-like, Mac-Activated, TAM-SPP1+, Mac-SLC40A1+, Mac-TGM2+, and Alveolar Mac-Macro+. Here, Mon refers to monocytes, and Mac refers to macrophages.

**Figure 7.**
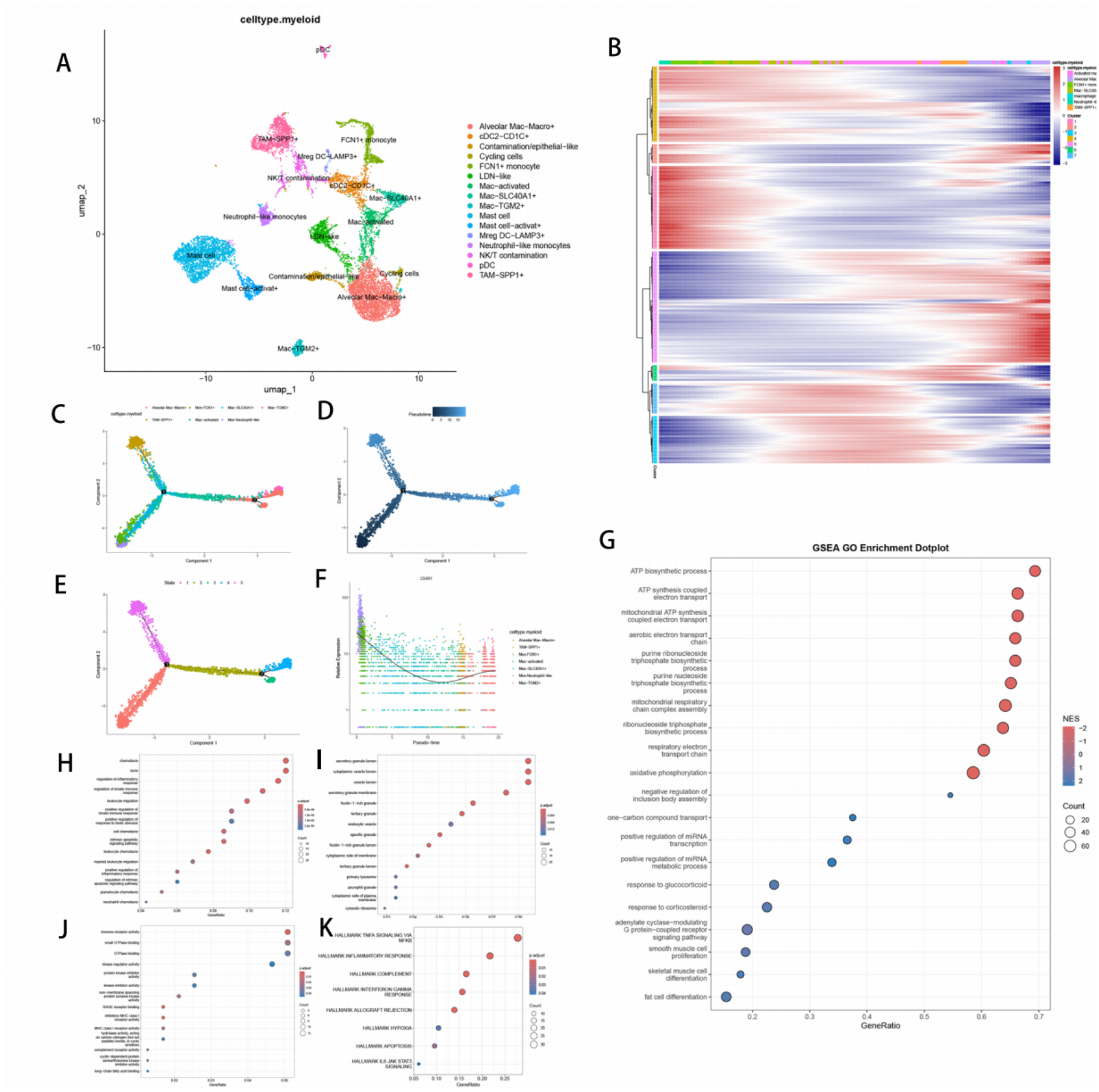
Dynamic changes in C5AR1 expression during myeloid remodeling in NSCLC. (A) Reclustering and annotation of myeloid-cell subpopulations. (B) Branched expression analysis modeling heatmap of genes associated with branch point 1. (C-F) Monocle2 pseudotime trajectories showing transitions from monocyte-like cells toward tumor-associated and mature macrophage states, together with dynamic C5AR1 expression. (G) Gene set enrichment analysis of genes correlated with C5AR1 expression. (H-J) Functional enrichment analyses of the C5AR1-containing pseudotime gene module. (K) Gene set enrichment analysis based on genes correlated with C5AR1 expression.

In the Monocle2 pseudotime trajectory analysis, different myeloid subpopulations showed clear branching patterns along the inferred pseudotime trajectory(Fig.S5A-F). The early stage was mainly composed of Mon Neutrophil-like and Mon FCN1+ cells. As pseudotime progressed, cells appeared to diverge toward different branches(Fig.7C-E). One branch tended toward TAM-SPP1+ tumor-associated macrophages, whereas another branch tended toward relatively mature tissue-resident-like macrophage populations, including Mac-SLC40A1+, Mac-TGM2+, and Alveolar Mac-Macro+ cells. During this process, C5AR1 expression showed a dynamic pattern characterized by relatively high expression at early pseudotime and a gradual decrease along pseudotime progression(Fig.7F). This trend was broadly consistent with the previously observed reduction of C5AR1 in tumor tissues and tumor-associated myeloid cells, suggesting that C5AR1 may be more closely associated with early monocyte–macrophage states or homeostatic myeloid inflammatory features.

Subsequently, BEAM analysis was performed at branch point 1 to identify branch-dependent genes, and a branched heatmap was generated based on their dynamic expression patterns across different pseudotime branches(Fig.7B). The gene module containing C5AR1(module 1)was extracted for enrichment analysis. The enrichment results indicated that this module was mainly enriched in biological processes and functional terms related to chemotaxis and migration, leukocyte migration, regulation of inflammatory responses, innate immune regulation, immune receptor activity, complement receptor activity, and myeloid granule/vesicle-associated structures. These findings suggest that the module may be associated with myeloid cell chemotaxis, innate immune inflammatory responses, and inflammatory mediator release(Fig.7H-J). Hallmark analysis further showed that this module was enriched in pathways such as tumor necrosis factor alpha (TNFA) signaling via nuclear factor kappa B(NF-κB), inflammatory response, complement, interferon gamma response, hypoxia, and apoptosis(Fig.7K). Combined with the pseudotime results, the gradual decrease in C5AR1 expression along myeloid state progression suggests that C5AR1 may mark a myeloid cell state characterized by chemotactic migration, complement-related inflammation, and immune surveillance. Its downregulation in tumors may reflect remodeling or suppression of these myeloid functions within the NSCLC microenvironment. We next performed correlation analysis between C5AR1 expression and the whole-gene expression profile, and a ranked gene list based on correlation coefficients was used for GSEA. The analysis showed that C5AR1-associated gene rankings exhibited an apparent bidirectional functional divergence. Terms with negative NES were highly concentrated in mitochondrial energy metabolism and oxidative respiration-related processes, suggesting that programs related to mitochondrial translation, electron transport chain, oxidative phosphorylation, and adenosine triphosphate(ATP) synthesis were mainly enriched at the C5AR1-negatively correlated end of the ranked gene list. In contrast, terms with positive NES were more inclined toward inflammatory sensing, pattern recognition, and immune regulatory functions(Fig.7G).

### Molecular Docking and Molecular Dynamics Simulations

To further evaluate, at the structural level, the potential interactions between aromatic amine compounds and core target proteins, we first performed molecular docking between the proteins encoded by nine core genes and three aromatic amine compounds(The complete docking-energy matrix for the nine core proteins and three aromatic amines is summarized in Table.1). Subsequently, C5AR1 was selected to construct complexes with 2-NA, 4-ABP, and o-TOL, respectively, followed by 100 ns molecular dynamics simulations as a supplementary methodological validation. Overall, the docking results showed certain differences in the binding capacities of different aromatic amines with the core proteins. In general, 2-NA and 4-ABP exhibited stronger binding tendencies, whereas o-TOL showed relatively weaker binding affinities overall (Fig.8A–C.a). Taking C5AR1 as an example, the docking binding energies of 2-NA, 4-ABP, and o-TOL were −7.8, −6.7, and −5.9 kcal/mol, respectively, suggesting that 2-NA had the strongest static binding potential among the three compounds. This result was broadly consistent with its higher stability observed in subsequent molecular dynamics simulations, and also aligned with the hypothesis derived from the preceding network toxicology and mechanistic analyses that different aromatic amines may exert distinct perturbation capacities toward the same receptor.

**Figure 8.**
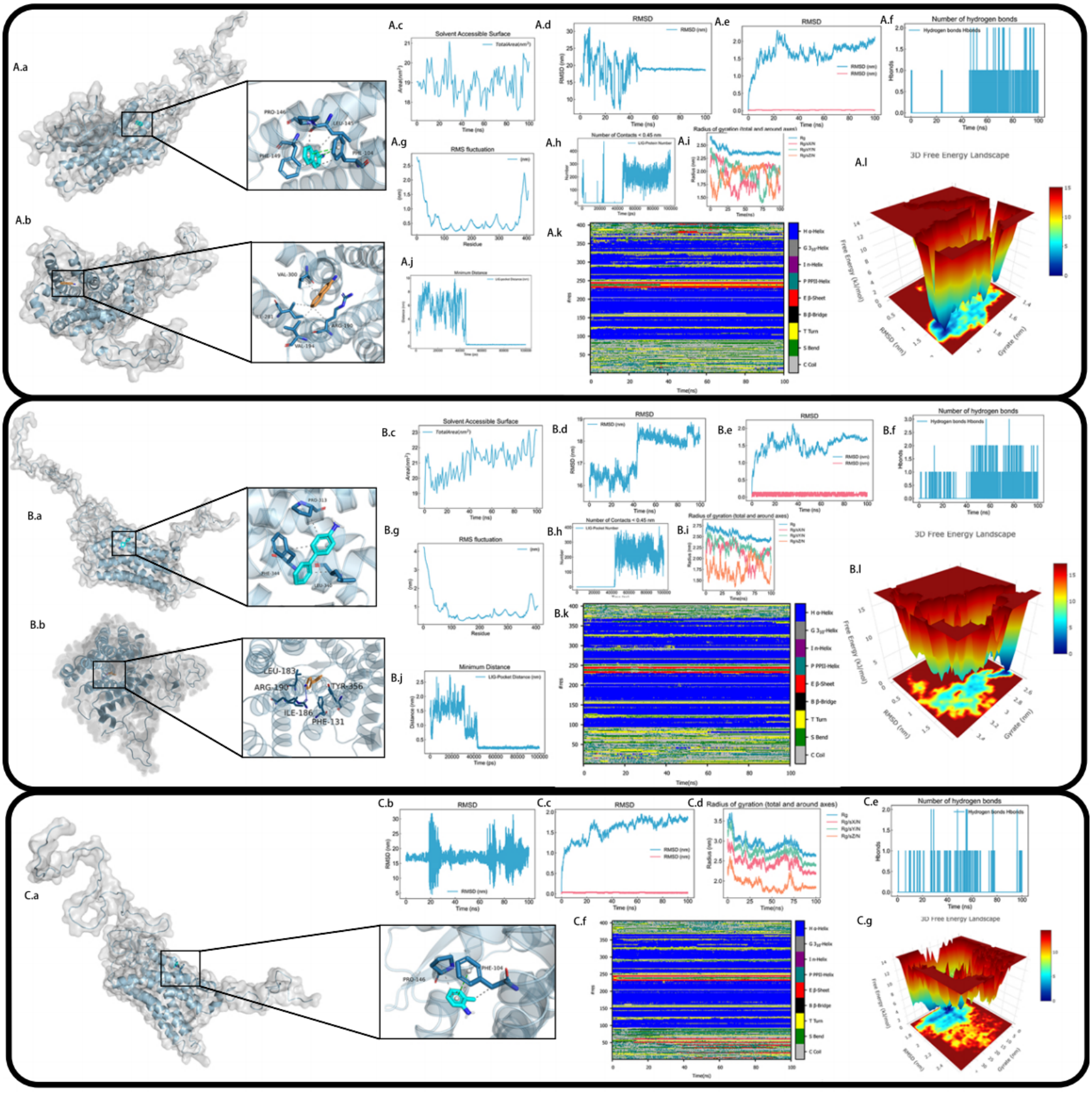
Molecular docking and 100-ns molecular-dynamics simulations of aromatic amines with C5AR1. (A) 2-NA-C5AR1 complex. (A.a) Molecular docking pose and binding-site residues. (A.b) Representative complex conformation from molecular-dynamics simulation. (A.c) Solvent-accessible surface area (SASA). (A.d) RMSD of 2-NA relative to C5AR1. (A.e) RMSD profiles of the C5AR1-2-NA complex. (A.f) Number of hydrogen bonds. (A.g) Root-mean-square fluctuation (RMSF) of C5AR1 residues. (A.h) Number of ligand-pocket contacts. (A.i) Radius of gyration (Rg). (A.j) Minimum ligand-pocket distance. (A.k) Secondary-structure evolution. (A.l) Three-dimensional free-energy landscape. (B) 4-ABP-C5AR1 complex. (B.a) Molecular docking pose and binding-site residues. (B.b) Representative complex conformation from molecular-dynamics simulation. (B.c-l) SASA, RMSD, hydrogen-bond number, RMSF, ligand-pocket contacts, Rg, minimum ligand-pocket distance, secondary-structure evolution, and three-dimensional free-energy landscape, respectively. (C) o-TOL-C5AR1 complex. (C.a) Molecular docking pose and binding-site residues. (C.b-c) RMSD profiles. (C.d) Rg. (C.e) Number of hydrogen bonds. (C.f) Secondary-structure evolution. (C.g) Three-dimensional free-energy landscape. 2-NA, 2-naphthylamine; 4-ABP, 4-aminobiphenyl; o-TOL, o-toluidine

As shown in the complex conformations presented in Fig.7, both 2-NA and 4-ABP were able to enter a local pocket region of C5AR1 and form relatively well-defined embedded conformations. The molecular dynamics trajectories further indicated that both compounds tended to occupy a pocket region associated with the interaction between C5AR1 and G protein after approximately 50 ns. Specifically, 2-NA stably embedded within a local binding cavity formed by surrounding hydrophobic residues and established a binding network mainly involving hydrophobic interactions, π–π stacking, and short-range non-covalent interactions with neighboring residues (Fig.8A.b–l). Subsequent trajectory analyses suggested that this complex gradually reached a relatively stable state during the later phase of the simulation. The solvent-accessible surface area (SASA) of the binding pocket region showed only limited fluctuations, while the RMSD and radius of gyration (Rg) entered a relatively stable phase after early structural adjustment. The minimum distance between the ligand and the binding pocket remained low in the later stage, and the number of contacts was maintained for most of the simulation period, indicating that 2-NA could sustain continuous contact with the C5AR1 pocket region under dynamic conditions. The number of hydrogen bonds remained generally low and appeared intermittently during the simulation, suggesting that the stability of this complex was more likely driven primarily by hydrophobic effects and aromatic ring-associated interactions rather than persistent hydrogen-bond anchoring. The free energy landscape also exhibited a relatively concentrated low-energy basin, indicating that the system could converge toward a comparatively stable conformational state after 2-NA binding. Taken together, 2-NA not only displayed a lower binding energy in static docking but also showed favorable conformational maintenance during dynamic simulation, making it the compound with the most convincing evidence for interaction with C5AR1 among the three aromatic amines.

The 4-ABP–C5AR1 complex also exhibited a tendency toward binding, although its binding pattern differed from that of 2-NA (Fig.8B.b–l). The enlarged structural view showed that 4-ABP could enter the corresponding region of C5AR1 and contact surrounding residues. However, its aromatic bicyclic structure and amino substitution altered both the depth of pocket insertion and the pattern of contacts with key residues. The molecular dynamics results indicated that the 4-ABP complex underwent a certain degree of conformational rearrangement during the early phase of the simulation, followed by gradual stabilization. The minimum distance between the ligand and the binding pocket decreased during the later stage and remained at a relatively low level, suggesting that 4-ABP did not dissociate from the pocket but instead maintained binding through a repositioned pose that was more compatible with the dynamic environment. Hydrogen-bond analysis showed that 4-ABP could form intermittent hydrogen bonds during the simulation, although the number of such bonds was also limited, indicating that its stabilization was still mainly dependent on nonpolar contacts. Residue fluctuation and secondary-structure analyses did not reveal large-scale abnormal changes, suggesting that 4-ABP binding did not markedly disrupt the overall structural stability of C5AR1. However, the SASA of the pocket region was slightly increased after 4-ABP binding, implying increased solvent exposure in this region, which may reflect enhanced local flexibility or mild conformational adjustment of the binding pocket. The free energy landscape also showed a relatively clear low-energy region, although it was more dispersed than that of 2-NA, suggesting that 4-ABP binding may correspond to multiple interconvertible local metastable states. These findings indicate that 4-ABP possesses a certain degree of dynamic binding capacity toward C5AR1, but its utilization of the binding site and stabilization mechanism are not identical to those of 2-NA.

In contrast, the o-TOL–C5AR1 complex, shown in the lower panel of the figure, exhibited relatively weak and unstable binding characteristics (Fig.8C.b–g). Although o-TOL obtained a negative binding energy during the static docking stage, subsequent molecular dynamics trajectories suggested that its initial docking pose could not be continuously maintained under dynamic conditions. The results showed that the distance between o-TOL and the receptor gradually increased during the simulation, the number of key contacts markedly decreased, and hydrogen bonds were difficult to maintain, indicating that this small molecule failed to establish a sufficiently stable interaction network with C5AR1. Meanwhile, its root-mean-square deviation (RMSD) and Rg displayed relatively more pronounced fluctuations, and the free energy landscape did not reveal a concentrated low-energy basin corresponding to a stable binding conformation; instead, it showed a more dispersed and shallow energy distribution. These features suggest that, under the C5AR1 binding pocket and 100 ns simulation conditions used in this study, o-TOL did not exhibit a stable direct binding mode comparable to those of 2-NA and 4-ABP. Rather, it may interact with the receptor in a transient, superficial, or dynamically reversible manner. This result implies that the effect of o-TOL on C5AR1-related pathways may not primarily depend on stable occupation of this binding pocket, but may instead involve indirect regulation, alternative binding regions, or mechanisms mediated by metabolites.

Overall, the molecular dynamics simulations provided partial support for the molecular docking results. Both 2-NA and 4-ABP showed a tendency to form stable complexes with C5AR1, although their binding-site utilization and interaction patterns were not completely identical. In contrast, o-TOL did not exhibit clear evidence of stable binding. These findings suggest that the three aromatic amines may possess distinct molecular recognition characteristics in their interactions with C5AR1.

## Discussion

In this study, three aromatic amine compounds, namely 4-ABP, 2-NA, and o-TOL, were used as the starting point. By integrating compound target prediction, NSCLC differential expression analysis, and WGCNA-based multilayer cross-restriction, 142 candidate genes were finally obtained to represent the potential intersection between aromatic amine-related molecular perturbations and lung cancer-associated expression profiles. Functional enrichment analysis suggested that these three aromatic amine compounds may be associated with a continuous pathological process involving metabolic activation, genotoxic damage, inflammatory responses, and immune microenvironment remodeling.

The carcinogenic effects of aromatic amines usually begin with genotoxic injury after metabolic activation. After entering the body, 4-ABP, 2-NA, and o-TOL can be metabolized into reactive intermediates, inducing DNA adducts, oxidative stress, and DNA damage repair responses(2021). XRCC2 and RAD54B, identified in this study, are involved in DNA repair and homologous recombination(Rehman et al., 2020), suggesting that aromatic amines may contribute to NSCLC by disrupting genomic stability. However, lung carcinogenesis is not driven only by epithelial mutations. Long-term chemical exposure may also cause persistent epithelial injury, cell death, damage-associated molecular pattern (DAMP) release, local inflammation, complement activation, myeloid recruitment, and tissue repair. Thus, the enrichment of exposure-related genes in metabolism, DNA damage, and inflammatory receptor signaling suggests a coupled process of “epithelial genotoxic injury–immune microenvironment remodeling” in aromatic amine-related NSCLC.

Using machine learning, this study identified nine core genes from 142 exposure-related candidates. Among them, C5AR1 has membrane receptor properties, myeloid localization, and GPCR inflammatory signaling features(Riquelme et al., 2019). It may link aromatic amine-induced tissue injury and chronic inflammation with monocyte/macrophage remodeling, CAF expansion, extracellular matrix (ECM) remodeling, and effector immune suppression. Given its clear SHAP contribution and strongest single-gene discriminative ability, C5AR1 was further emphasized beyond the nine-gene model. Previous studies indicate that C5AR1 has evolved from a classical complement inflammatory receptor to a tumor microenvironment regulatory node(Zhou et al., 2025). Consistently, our immune infiltration analysis showed that C5AR1-associated myeloid states correlated with CAFs, monocytes/macrophages, and effector immune cells, suggesting a role in myeloid–stromal–immune remodeling in NSCLC. Lung cancer cells can produce C5A and shape a microenvironment favorable for tumor growth (Corrales et al., 2012) and metastasis.

Similar mechanisms have been reported in other cancers. C5A can stimulate polymorphonuclear myeloid-derived suppressor cells (PMN-MDSCs) and promote NET-mediated tumor invasion(Ortiz-Espinosa et al., 2022). In gastric cancer, C4BPA enhances M2 polarization and tumor progression through C5AR1 (Zhang et al., 2026). These findings are consistent with our immune infiltration results, although whether similar mechanisms occur in NSCLC and how aromatic amines participate require validation. C5AR1 can also promote Mreg migration, FoxP3+ iTreg induction, and TGF-β1 secretion, contributing to immunosuppression(Riquelme et al., 2019). In some tumors, C5AR1 also has cell-autonomous pro-tumor effects: C5a activates C5aR/CD88 on tumor cells, inducing cytoskeletal remodeling, motility, invasion, and MMP release(Nitta et al., 2013). C5AR1 overexpression can activate the TLR1/2–MyD88 pathway and enhance malignant phenotypes (Liu et al., 2024). Blocking C5AR1 inhibits tumor growth and metastasis(Ajona et al., 2018), improves immune checkpoint blockade efficacy, and prolongs survival(Ajona et al., 2017, Li et al., 2024). High-C5AR1 TAMs suppress CD8+ T cells, whereas C5AR1 blockade reprograms TAMs to support CD8+ T-cell cytotoxicity; knockout or inhibition of C5AR1 can shift TAMs from pro-tumor to anti-tumor states(Luan et al., 2024). Notably, C5AR1 and C5AR2 differ: C5AR1 loss or blockade reduces MDSC/TAM/Treg infiltration and enhances T-cell antitumor responses, whereas C5AR2 loss may worsen tumor progression, suggesting that C5AR1 is more pro-tumorigenic, while C5AR2 may act as a negative regulator or decoy receptor(Nabizadeh et al., 2019, Ding et al., 2020).

In this study, however, C5AR1 showed a decreasing trend in both bulk and single-cell tumor datasets, and this difference remained after isolating myeloid cells. This is not fully consistent with previous reports of high C5AR1 expression in NSCLC(Gu et al., 2013). Although expression patterns vary, relatively high C5AR1 expression is generally associated with poor prognosis. Therefore, C5AR1 should not be simply defined as an “upregulated pro-tumor receptor” in NSCLC. Its decrease may reflect weakened myeloid homeostasis, complement sensing, or inflammatory surveillance during tumor progression, while residual C5AR1-positive myeloid cells may still participate in tumor-niche remodeling. Immune infiltration results support this view: high C5AR1 expression was positively associated with monocytes, M2 macrophages, and CAFs, but negatively associated with activated NK cells, Tfh cells, and plasma cells, suggesting links to immunosuppression and CAF expansion.

Single-cell pseudotime analysis further showed that C5AR1 was mainly expressed in early monocytes and gradually declined as myeloid cells progressed toward mature or tumor-adapted macrophage states, including TAM-SPP1+, Mac-SLC40A1+, Mac-TGM2+, and Alveolar Mac-Macro+ cells. Its pseudotime module was enriched in chemotaxis, leukocyte migration, inflammatory regulation, innate immunity, complement receptor activity, TNFA signaling via NF-κB, inflammatory response, interferon gamma response, hypoxia, and apoptosis. These results suggest that C5AR1 marks early/homeostatic myeloid states with complement sensing, migration, and inflammatory surveillance functions. Its decline may reflect stage-specific exhaustion, replacement, or compensatory remodeling rather than complete functional loss. C5AR1-related GSEA showed enrichment of mitochondrial respiration and oxidative phosphorylation among negatively correlated genes. Previous work showed that macrophage C5AR1 can localize to the mitochondrial membrane and, after cholesterol crystal stimulation, shift the electron transport chain from ATP production toward ROS generation and glycolysis, promoting IL1B transcription and mature IL-1β production (Niyonzima et al., 2021). Thus, C5AR1-associated myeloid cells may undergo metabolic reprogramming from oxidative respiration to ROS-mediated inflammation and glycolytic dependence.

CellChat analysis showed that although C5AR1 was globally downregulated in tumors, C5AR1-positive myeloid subsets retained strong communication, mainly through MHC-II, MIF, APP, FN1, GALECTIN, and SPP1 pathways, which are linked to immunosuppression, suppressive TAM differentiation, and ECM adhesion(Ma et al., 2024, Matsubara et al., 2023, Wang et al., 2024, Xie et al., 2023). Their specific ligand–receptor pairs were enriched in the MHC-II axis, including HLA-DRA/DRB/DPA/DPB/DQA/DQB, suggesting strong antigen-presentation potential. Whether this promotes antitumor immunity or immunosuppression depends on T-cell subsets and costimulatory context(Kerdidani et al., 2022). Enhanced MIF– CD74/CD44/CXCR4 input suggests that Myeloid_C5AR1+ cells are shaped by inflammatory chemotactic signals, supporting survival, recruitment, and immunoregulatory phenotypes(Youness et al., 2025). SPP1–CD44 and APP–CD74 are key tumor–TAM communication axes that promote M2-like polarization and immunosuppression(Chen et al., 2026, Matsubara et al., 2023), suggesting that high C5AR1 expression in monocytes may indicate differentiation toward TAM-SPP1+ cells. FN1–integrin/CD44/SDC4 input suggests that fibronectin-rich stromal niches promote myeloid adhesion, migration, and retention (Stinson et al., 2024). Meanwhile, C5AR1 was negatively correlated with E-cadherin, indicating enhanced EMT (Gu et al., 2013). Together, these findings suggest a pro-invasive microenvironment driven by epithelial adhesion loss and ECM remodeling.

Thus, “pro-tumor function” and “lower tumor C5AR1 expression” are not contradictory. They may reflect coexistence of overall expression decline and functional activation of residual C5AR1-positive subsets(Pakvisal et al., 2022). Therapeutic-pressure studies also support C5AR1+ TAM plasticity. In PARPi-resistant breast cancer, C5AR1+ TAM_C3 was associated with olaparib resistance and could transfer resistance to sensitive tumors(Li et al., 2024). C5AR1 blockade relieved TAM-mediated immunosuppression and enhanced CD8+ T-cell antitumor activity in a CXCL9-dependent manner (Luan et al., 2024). Although treatment information in the public datasets was incomplete, these findings help explain the discrepancy between C5AR1 expression level and pro-tumor function.

Molecular docking and dynamics simulations further supported a potential structural association between aromatic amines and C5AR1. 2-NA and 4-ABP showed relatively stable binding to C5AR1, suggesting possible regulation through direct binding, local conformational disturbance, or receptor microenvironment alteration. o-TOL did not form a stable complex under the defined pocket and simulation conditions, but this does not exclude its involvement in C5AR1-related mechanisms. Integrating network toxicology, immune infiltration, pseudotime, and cell–cell communication results, C5AR1 may serve as a key node linking aromatic amine-related epithelial injury, complement inflammation, and myeloid immune remodeling. o-TOL may act more indirectly by regulating C5AR1 expression, upstream complement/inflammatory signals, myeloid recruitment and differentiation, or metabolite-mediated pathway disturbance. Overall, all three aromatic amines may participate in C5AR1-related pathological networks, but with different modes: 2-NA and 4-ABP may favor direct receptor binding or conformational effects, whereas o-TOL may mainly act through indirect regulation, transient contact, or metabolite-driven pathway effects.

This study has several limitations. First, TCGA and GEO cohorts lack individual-level aromatic amine exposure data; therefore, the “potential aromatic amine-related” association is based mainly on overlap between network toxicology targets and NSCLC transcriptomic features, providing mechanistic clues rather than causal evidence. Second, the machine learning model was built from retrospective public datasets and may be affected by sample source, platform, tissue composition, and batch effects; validation in prospective, multicenter, exposure-stratified cohorts is needed. Third, immune infiltration, cell–cell communication, and pseudotime analyses are computational inferences and require confirmation by spatial transcriptomics, immunohistochemistry, multiplex immunofluorescence, or flow cytometry. Finally, docking and molecular dynamics provide only structural hypotheses, and whether aromatic amines directly bind or regulate C5AR1 remains to be experimentally verified.

Based on the above results, this study proposes a possible “aromatic amine exposure–epithelial injury–complement inflammation–myeloid remodeling” model for NSCLC development. After metabolic activation through xenobiotic metabolism, aromatic amine compounds such as 4-ABP, 2-NA, and o-TOL may induce DNA damage, oxidative stress, and metabolic reprogramming. These epithelial injuries may further alter the local immune niche of lung tissue through cell death, inflammatory mediator release, and complement activation. In adjacent or relatively normal lung tissues, C5AR1-high monocyte–macrophage populations may represent a homeostatic or early inflammatory myeloid state with complement sensing, chemotactic migration, and inflammatory surveillance functions. In NSCLC, this state may gradually decrease, while changes in C5AR1 expression are accompanied by increased suppressive TAM states, enhanced SPP1/FN1/MIF-related communication, CAF expansion, ECM remodeling, and reduced effector immune cells. This model may help explain both the enrichment of aromatic amine candidate genes in xenobiotic metabolism, DNA damage response, and GPCR inflammatory signaling, and the observation that C5AR1 is downregulated in both bulk tissue and myeloid cells, while C5AR1-positive myeloid cells still display relatively strong communication activity.

### Conclusions

This integrative analysis identifies C5AR1-associated myeloid remodeling as a candidate molecular connection between aromatic amine-associated perturbations and the NSCLC immune microenvironment. The findings suggest that aromatic amine-related molecular alterations may converge on processes involving xenobiotic metabolism, DNA damage, complement-inflammatory signaling, and monocyte-to-macrophage state transitions. Although overall C5AR1 expression was reduced in NSCLC, residual C5AR1-positive myeloid populations displayed active communication involving antigen-presentation, inflammatory, and extracellular-matrix-remodeling pathways. These results provide a hypothesis-generating framework for future exposure-stratified clinical studies and experimental validation of the potential roles of C5AR1 and aromatic amines in NSCLC.

**Table 1:** Binding energy of core genes and major compounds.

| Genes | aromatic amine | binding energy |
|---|---|---|
| C5AR1 | 4-ABP | -6.7 |
|  | 2-NA | -7.8 |
|  | OR | -5.9 |
| CA9 | OR | -6.2 |
|  | 4-ABP | -7.0 |
| Genes | aromatic amine | binding energy |
|  | 2-NA | -8.3 |
| EPHB3 | OR | -5.9 |
|  | 4-ABP | -6.4 |
|  | 2-NA | -7.4 |
| HSD17B1 | 2-NA | -7.8 |
|  | 4-ABP | -6.7 |
|  | OR | -5.7 |
| IL3RA | OR | -5.5 |
|  | 4-ABP | -6.9 |
|  | 2-NA | -7.4 |
| RAD54B | 2-NA | -6.4 |
|  | 4-ABP | -6.3 |
|  | OR | -5.2 |
| RAPGEF4 | OR | -5.3 |
|  | 2-NA | -7.3 |
|  | 4-ABP | -7.8 |
| RGS1 | 2-NA | -7.0 |
|  | 4-ABP | -6.1 |
|  | OR | -5.2 |
| XRCC2 | OR | -5.6 |
|  | 4-ABP | -6.9 |
|  | 2-NA | -7.0 |

## Declarations

### Ethics approval and consent to participate

Not applicable.

### Consent for publication

Not applicable.

### Availability of data and materials

The TCGA-LUNG bulk RNA-sequencing expression data and corresponding clinical annotations analyzed in this study were obtained from the UCSC Xena browser (https://xenabrowser.net/). The five Gene Expression Omnibus (GEO) datasets, GSE81089, GSE18842, GSE19188, GSE30219, and GSE200972, are publicly available from GEO (https://www.ncbi.nlm.nih.gov/geo/) under their respective accession numbers. The R scripts used for data preprocessing, statistical analyses, machine-learning modeling, and visualization are available from the corresponding authors upon reasonable request. No new datasets were generated in this study.

### Code availability

The underlying code for this study is not publicly available but may be made available to qualified researchers on reasonable request from the corresponding author.

### Authors’ contributions

H.C and P.C contributed equally to this work.

H.C and P.C: Conceptualization, methodology, data curation, formal analysis, visualization, and writing-original draft.

L.T and Q.G: Provided valuable suggestions for the study. H.P: Design and layout; partial image creation.

H.J and L.L: Supervision, project administration, writing-review, and critical revision of the manuscript. H.J and L.L are the corresponding authors. All authors have read and approved the final manuscript.

## Acknowledgements

Not applicable.

## Authors’ information

Not applicable.

## Abbreviation

4-ABP: 4-aminobiphenyl
2-NA: 2-naphthylamine
o-TOL: o-toluidine
IARC: International Agency for Research on Cancer
AUC: area under the receiver operating characteristic curve
BEAM: branched expression analysis modeling
BP: biological process
CC: cellular component
CI: confidence interval
ComBat: empirical Bayes batch-effect correction method
CTD: Comparative Toxicogenomics Database
DCA: decision curve analysis
DEGs: differentially expressed genes
Enet: Elastic Net
FDR: false discovery rate
GBM: gradient boosting machine
GEO: Gene Expression Omnibus
GO: Gene Ontology
KEGG: Kyoto Encyclopedia of Genes and Genomes
LDA: linear discriminant analysis
log2FC: base-2 logarithm of fold change
PCA: principal component analysis
PPI: protein-protein interaction
RF: random forest
ROC: receiver operating characteristic
SHAP: SHapley Additive exPlanations
SVA: surrogate variable analysis
SVM: support vector machine
TCGA: The Cancer Genome Atlas
TOM: topological overlap matrix
WGCNA: weighted gene co-expression network analysis
XGBoost: extreme gradient boosting
CAF: cancer-associated fibroblast
CIBERSORTx: Cell-type Identification By Estimating Relative Subsets Of RNA Transcripts x
DAMP: damage-associated molecular pattern
ECM: extracellular matrix
HLA: human leukocyte antigen
HLA-II: human leukocyte antigen class II
LM22: leukocyte matrix 22
LUAD: lung adenocarcinoma
LUSC: lung squamous cell carcinoma
MCP-counter: Microenvironment Cell Populations-counter
MDSC: myeloid-derived suppressor cell
MHC-II: major histocompatibility complex class II
NK: natural killer
NKT: natural killer T
NSCLC: non-small cell lung cancer
PMN-MDSC: polymorphonuclear myeloid-derived suppressor cell
scRNA-seq: single-cell RNA sequencing
TAM: tumor-associated macrophage
Tfh: T follicular helper cell
Treg: regulatory T cell
UMAP: uniform manifold approximation and projection
CHARMM: Chemistry at HARvard Macromolecular Mechanics
MOL2: Tripos Mol2 molecular structure file format
NPT: constant number of particles, pressure, and temperature ensemble
PDBQT: Protein Data Bank, Partial Charge (Q), and Atom Type (T) file format
Rg: radius of gyration
RMSD: root-mean-square deviation
RMSF: root-mean-square fluctuation
SASA: solvent-accessible surface area
SDF: structure-data file
SMILES: simplified molecular-input line-entry system
TIP3P: transferable intermolecular potential with 3 points
APP: amyloid beta precursor protein
ATP: adenosine triphosphate
C5AR1 / C5aR1 / CD88: complement C5a receptor 1
CXCL: C-X-C motif chemokine ligand
DNA: deoxyribonucleic acid
FN1: fibronectin 1
GPCR: G protein-coupled receptor
MIF: macrophage migration inhibitory factor
MyD88: myeloid differentiation primary response 88
NF-kB: nuclear factor kappa B
RNA: ribonucleic acid
ROS: reactive oxygen species
SPP1: secreted phosphoprotein 1
TLR: Toll-like receptor
TNFA: tumor necrosis factor alpha
VEGF: vascular endothelial growth fact

